# Disrupting methionine metabolism with MAT2A inhibitor AG-270 in triple negative breast cancer

**DOI:** 10.64898/2026.12.23.776476

**Authors:** Shams Shams, Yanxiang Li, Eric Luo, Emily Hyde, Md Salman Shakil, M. Elena Díaz-Rubio, Xiaoyang Su, Matthew J. McBride

**Affiliations:** Department of Chemical Biology, Ernest Mario School of Pharmacy, Rutgers University, Piscataway, NJ, USA; Rutgers Cancer Institute of New Jersey, Rutgers University, New Brunswick, NJ, USA; Center for Metabolomics and Bioanalysis (CEMBIO) School of Pharmacy, Universidad San Pablo-CEU, CEU Universities, Urbanización Montepríncipe, Boadilla del Monte, Spain; Department of Medicine, Rutgers-Robert Wood Johnson Medical School, Rutgers University, New Brunswick, New Jersey, USA

**Author notes:** These authors contributed equally (Shams Shams, Yanxiang Li, Eric Luo).

## Abstract

Methionine metabolism supports cancer growth by producing the global methyl donor S-adenosylmethionine (SAM). Manipulating SAM availability through pharmacological inhibition of Methionine Adenosyltransferase 2A (MAT2A) is under clinical investigation for treating numerous cancer types, including Triple Negative Breast Cancer (TNBC), when there is a chromosomal deletion leading to loss of the methionine salvage enzyme MTAP. However, the impact of MAT2A inhibition on metabolite levels downstream of SAM in the methionine cycle in TNBC cells is unknown. Here we show that TNBC cells require exogenous uptake of methionine to maintain SAM levels and support cell growth due to low rates of endogenous generation of methionine from homocysteine. Treatment of MTAP-loss TNBC cell lines with the MAT2A inhibitor AG-270 reduces cell viability, colony formation, and migration. Downstream of SAM depletion, LC-MS metabolomics show that AG-270 treatment reduces homocysteine levels and increases oxidative stress. Restoring homocysteine levels through exogenous supplementation is insufficient to rescue the growth of AG-270 treated cells. Such findings show that AG-270 disrupts metabolism downstream of SAM in the methionine cycle, yet these downstream metabolic alterations are independent of the therapeutic benefit of targeting MAT2A in TNBC cells with MTAP-loss.

## INTRODUCTION

Triple-negative breast cancer (TNBC) accounts for approximately 15-20% of breast cancer cases and is marked by highly aggressive behavior, early metastasis, and limited effective targeted therapeutic options due to the absence of hormone receptor expression and HER2 amplification.^1^ Metabolic reprogramming is a hallmark of cancer, and alterations in one-carbon (1C) metabolism have emerged as a potential vulnerability in several tumor types, including TNBC. One-carbon metabolism, mediated by the folate and methionine cycles, integrates nutrient inputs to sustain purine and thymidine biosynthesis, amino acid homeostasis, epigenetic methylation, and redox defense.^2–5^

At the center of the methionine cycle, methionine adenosyltransferase 2A (MAT2A) catalyzes the conversion of methionine to SAM, linking methionine availability to methylation reactions, polyamine synthesis, the transsulfuration pathway and synthesis of the major antioxidant glutathione (GSH).^6–8^ Two complementary strategies seek to exploit this node for cancer therapy: dietary methionine restriction (MR), which lowers SAM indirectly by reducing circulating methionine, and pharmacological MAT2A inhibition, which depletes intracellular SAM directly by blocking synthesis from methionine^9–12^. MR inhibits tumor growth in preclinical models and is tolerable in early human studies, although sustained adherence is difficult.^13, 14^ In TNBC, MR increases oxidative stress and exposes a dependency on the thioredoxin pathway that can be exploited with thioredoxin reductase inhibitors.^15, 16^ Pharmacological inhibition of MAT2A is under active clinical development for genomically defined cancers with loss of chromosomal region 9p21.3.^17, 18^ This genomic alteration results in the loss of the methionine salvage pathway enzyme methylthioadenosine phosphorylase (MTAP) leading to the accumulation of 5-methylthioadenosine (MTA), which inhibits protein arginine methyltransferase 5 (PRMT5)-mediated arginine methylation of histone tails.^19, 20^ Depletion of SAM by MAT2A inhibition further suppresses arginine histone methylation to block tumor growth. It is estimated that up to 10% of TNBC patients have tumors with MTAP loss and thus are predicted to have therapeutic benefit from treatment with a MAT2A inhibitor.^21, 22^

AG-270 is the first-in-class oral MAT2A inhibitor to reach the clinic^23^. It is a pyrazolo[1,5-a]pyrimidinone, a chemotype unrelated to methionine or adenosine, that binds the allosteric pocket at the MAT2A homodimer interface^20^. It is noncompetitive with both ATP and L-methionine and acts by closing the alpha-helix gates to trap the SAM reaction product, preventing product release rather than blocking substrate binding.^20^ In a first-in-human phase I trial, AG-270 reduced plasma SAM by 54-70% at steady state with a concomitant exposure-dependent increase in plasma methionine, a trend toward decreased tumor dimethylarginine levels, and produced early evidence of antitumor activity.^23^ Mechanistic studies with MAT2A inhibitors have focused on the consequences of SAM depletion in MTAP-loss cells, showing it leads to reduced PRMT5-dependent mRNA splicing and induction of DNA damage.^19^

In the specific context of TNBC, the impact of MAT2A inhibition on methionine cycle metabolism downstream of SAM remains uncharacterized, although MR in TNBC has been linked to glutathione depletion and oxidative stress.^15^ Consequently, we use functional assays to find that AG-270 has benefit in MTAP-loss TNBC cell lines and LC-MS metabolomics to determine that inhibition of SAM synthesis reduces homocysteine levels in a manner independent of cell growth.

## MATERIALS AND METHODS

### Cell Culture

Human triple negative breast cancer cell lines MDA-MB-231 (ATCC) and SUM**-**159PT (Cytion) were cultured in RPMI medium (Gibco, USA) supplemented with 10% fetal bovine serum (FBS; Gibco, USA), penicillin (100 U/mL), and streptomycin (100 µg/mL) at 37 °C in a humidified incubator with 5% CO₂. For methionine restriction experiments, cells were cultured in customized RPMI containing 0 to 100 µM L-Methionine prior to dilution with FBS (non-dialyzed, so residual levels of methionine are present). The MAT2A inhibitor AG**-**270 (MedChemExpress, USA) was dissolved in DMSO and stored at -20 °C according to the manufacturer’s instructions.

### Cell Viability

Cell viability was assessed using the Cell Counting Kit-8 (WST-8) assay (MedChemExpress, USA) following the manufacturer’s protocol. Briefly, cells were seeded at a density of 3,000 cells/well in 96-well plates and treated with varying concentrations of AG-270 for 72 hours in DMSO vehicle (final concentration of DMSO in media was 0.5%). Cell viability was quantified by adding WST-8 reagent and measuring absorbance at 450 nm using a microplate reader (BioTek Instruments, USA). The half-maximal inhibitory concentration (IC_50_) values for AG-270 in each cell line were calculated using GraphPad Prism (GraphPad Software, USA). Data were normalized to vehicle-treated controls and expressed as percent viability.

### Homocystine and Polyamine Supplementation

MDA-MB-231 and SUM-159PT cells were cultured in 6-well plates with 25,000 and 10,000 cells per well respectively and allowed to adhere for 24 hours in RPMI 10% FBS. Media was then replaced with RPMI 10% FBS with or without 100 µM L-homocystine (MedChemExpress, 626-72-2) or 1X polyamine culture supplement (Sigma, P8483) with 4 µM AG-270 or DMSO vehicle. After 72 hours, plates were either fixed with 10% trichloroacetic acid (TCA) at 4°C for 30 min or had their media and drugs replenished. After another 72 hours, the remaining plates were fixed with 10% TCA at 4°C for 30 min. Following fixation, plates were incubated with Sulfohodamine B (SRB) dye at room temperature for 30 min, washed three times with 1% acetic acid, then dried overnight. SRB dye was dissolved in a tris-base 10.5 pH solution and absorbance was measured at 510nm.

### Stable Isotope Tracing

Cells were cultured in 6-well plates, and after 24 hours, the media was replaced with RPMI without methionine and choline chloride (USBiological Science, 38210000) supplemented with 30 µM choline chloride (Millipore Sigma), 100 µM L-[U^13^C]-Methionine (Cambridge Isotope Laboratories, CLM-893), and 10% dialyzed FBS (Gibco). All cells were cultured with isotope tracers for 24 hours followed by harvesting for metabolite extractions.

### LC-MS Metabolomics

Cells in 6 well plates were washed once with PBS, and intracellular metabolites were extracted in 600 µL of cold methanol:water (80:20) with 1 mM N-ethylmaleimide (NEM).^24^ The cell extracts were centrifuged at 4°C for 30 min at 16,000 × g and the supernatant was transferred to LC-MS vial. LC-MS analysis for soluble metabolites was achieved on the quadrupole-orbitrap mass spectrometer Thermo Q Exactive PLUS (Thermo Scientific). The mass spectrometer was coupled to hydrophilic interaction chromatography (HILIC) via electrospray ionization. The LC separation was performed on a Vanquish Horizon UHPLC system (Thermo Fisher Scientific, Waltham, MA) with an XBridge BEH Amide column (150 mm × 2.1 mm, 2.5 μm particle size, Waters, Milford, MA) using a gradient of solvent A (95%:5% H2O:acetonitrile with 20 mM acetic acid, 40 mM ammonium hydroxide, pH 9.4) and solvent B (20%:80% H2O:acetonitrile with 20 mM acetic acid, 40 mM ammonium hydroxide, pH 9.4). The gradient was 0 min, 100% B; 3 min, 100% B; 3.2 min, 90% B; 6.2 min, 90% B; 6.5 min, 80% B; 10.5 min, 80% B; 10.7 min, 70% B; 13.5 min, 70% B; 13.7 min, 45% B; 16 min, 45% B; 16.5 min, 100% B; and 22 min, 100% B. The flow rate was 300 μL/min, the column temperature was set to 25°C, the autosampler temperature was set to 4°C, and the injection volume was 5 μL. MS scans were obtained in positive and negative ion mode with a resolution of 70,000 at m/z 200, automatic gain control target of 1e6, and an m/z scan range of 72 to 1000. Metabolite data was annotated and analyzed using El-MAVEN with a mass accuracy window of 10 ppm for peak selection.^25^ Isotope natural abundance correction for tracing experiment was performed using AccuCor.^26^

### Western Blot Analysis

Cells were lysed in RIPA buffer containing protease and phosphatase inhibitors (Santa Cruz Biotechnology, USA). Protein concentration was determined using the BCA assay (Thermo Fisher Scientific). Proteins were separated by SDS-PAGE and transferred to PVDF membranes (Millipore, USA). Membranes were probed with anti-MTAP (Cell Signaling Technology, #4158, 1:1000) and anti-β-actin (Cell Signaling Technology, #3700S, 1:1000). Protein bands were detected using the SuperSignal™ West Pico PLUS Chemiluminescent Substrate (Thermo Fisher Scientific) and visualized with a ChemiDoc imaging system (Bio-Rad, Hercules, CA, USA).

### Colony Formation Assay

Cells were seeded at low density (100 cells/well for MDA-MB-231 and 50 cells/well for SUM-159PT) in 6-well plates, treated with vehicle (0.5% DMSO) or AG-270 (4 µM), and maintained for 14 days. Colonies were fixed with 10% TCA for 30 min at 4°C, stained with 0.5% crystal violet for 1 hour, rinsed with tap water, and air-dried overnight. Colonies were manually quantified.

### Cell Migration Assay

Cells were grown in 6-well plates until they reached 80-90% confluency, after which a pipette tip was used to create a scratch wound on the cell monolayer. Cells were incubated with medium containing Vehicle (0.5% DMSO) or AG-270 (4 µM). Images of the wound were captured at 0, 24 and 48 hours. Relative wound width was calculated by dividing the average wound width at each time point by the initial wound width.

### Statistical Analysis

Data are presented as mean ± standard deviation (SD). Statistical comparisons between two groups were performed using an unpaired Student’s t-test. For multiple group comparisons, one-way analysis of variance (ANOVA) followed by Tukey’s post hoc test was applied. For volcano plots, the adjusted p value was calculated using the Benjamini-Hochberg procedure. Statistical significance was defined as *P* < 0.05. All analyses were conducted using GraphPad Prism version 10.10.0 (GraphPad Software, Boston, MA, USA). PCA plots were generated using MetaboAnalyst and volcano plots generated by VolcaNoseR.^27, 28^

## RESULTS

### Loss of methionine availability reduces methionine-derived metabolites in TNBC cells

Intracellular methionine in mammalian cells is generated from uptake of exogenous nutrient supply or endogenous methylation of homocysteine as part of the methionine cycle (Figure 1A).^4, 12^ Removing methionine completely from culture media is known to block growth of many cancer cell lines, including TNBC models^11, 16^. However, due to the requirement of methionine for protein synthesis, complete dietary loss of methionine is not tolerable. Consequently, strategies to reduce dietary methionine result in decreasing circulating methionine levels by ∼30-50% in mice and humans.^13^ To understand the influence of methionine nutrient availability on TNBC cell growth, we cultured the MDA-MB-231 cell line with varying concentrations of methionine. We found that 10-100 µM methionine in culture media had no impact on cell proliferation, suggesting methionine availability was in excess of growth demands (Figure 1B). Once methionine concentrations drop to below 10 µM, then cell proliferation was impaired. To identify the metabolite changes induced by the most severe nutrient deprivation, we performed water soluble metabolomics by liquid chromatography-mass spectrometry (LC-MS) on MDA-MB-231 cells cultured with standard levels of methionine (100 µM) and methionine-free media for 24 hours (Figure 1C). Full depletion of exogenous methionine caused a global change in intracellular metabolite levels (Figure 1D). This was driven by depletion in methionine itself and metabolites synthesized from methionine such as methionine sulfoxide, SAM, MTA and methylnicotinamide (Figure 1E-F).

**Figure 1.**
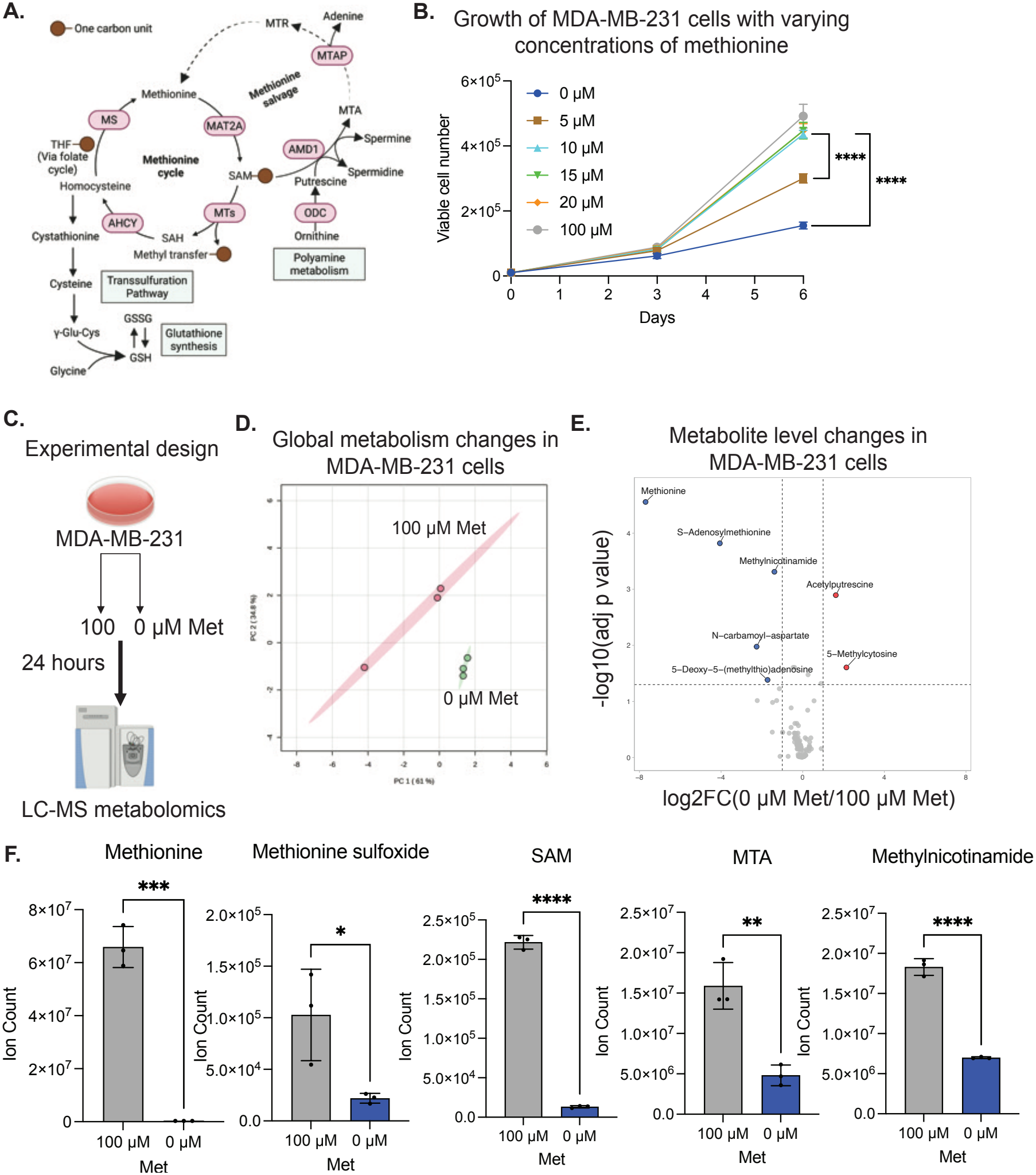
Cell growth and metabolite level changes following loss of extracellular methionine supply. (A) Schematic of methionine cycle. (B) Cell growth of MDA-MB-231 cells in culture media containing 0 to 100 µM methionine (n=6). (C) Schematic of experiment to measure metabolite levels. (D) PCA plot, (E) volcano plot and (F) bar graphs of metabolite changes measured by LC-MS in MDA-MB-231 cells cultured in 0 µM or 100 µM methionine for 24 hours (n=3). All data are reported as mean ± SD, p value by unpaired t test, adjusted p value using the Benjamini-Hochberg procedure for (E) and replicates (n) indicated. * denotes p < 0.05, ** denotes p < 0.01, *** denotes p < 0.001, **** denotes p < 0.0001.

### Exogenous uptake remains major source of intracellular methionine in TNBC cells despite reduced nutritional availability

Complete dietary restriction of methionine is not clinically feasible and circulating concentrations of methionine are typically in the 15-20 µM range in humans on a methionine-restricted diet^14^. Consequently, we performed LC-MS metabolomics on MDA-MB-231 cells cultured in 20 µM methionine-containing media to understand the impact on metabolite levels from depletion, yet not complete removal, of nutritional methionine availability. Similar to complete methionine deprivation, reduced extracellular methionine availability decreased intracellular methionine, methionine sulfoxide, and SAM levels (Figure 2A-B). While it is well established that cultured cells in nutrient rich media obtain nearly all of their intracellular methionine from uptake, it is unknown how the source of methionine is altered upon reduced availability^29^. To address this, we performed stable isotope tracing with [U^13^C]-methionine in MDA-MB-231 cells cultured with 100 µM (standard RPMI) and 20 µM methionine media and collected metabolite extracts at 24 hours (Figure 2C). Here, exogenous uptake from the culture media will produce methionine with a ^13^C-labeling of M+5, while endogenous methylation flux of homocysteine to generate methionine will result in M+4 labeling (Figure 2D). Even upon reduced methionine availability, nearly all of the intracellular methionine ^13^C-labeling was M+5, indicating uptake remains the major source (Figure 2E). Methionine production from endogenous methylation (represented by M+4 labeling) and protein degradation (represented by the unlabeled M+0 fraction) fail to compensate for the reduced extracellular supply.

**Figure 2.**
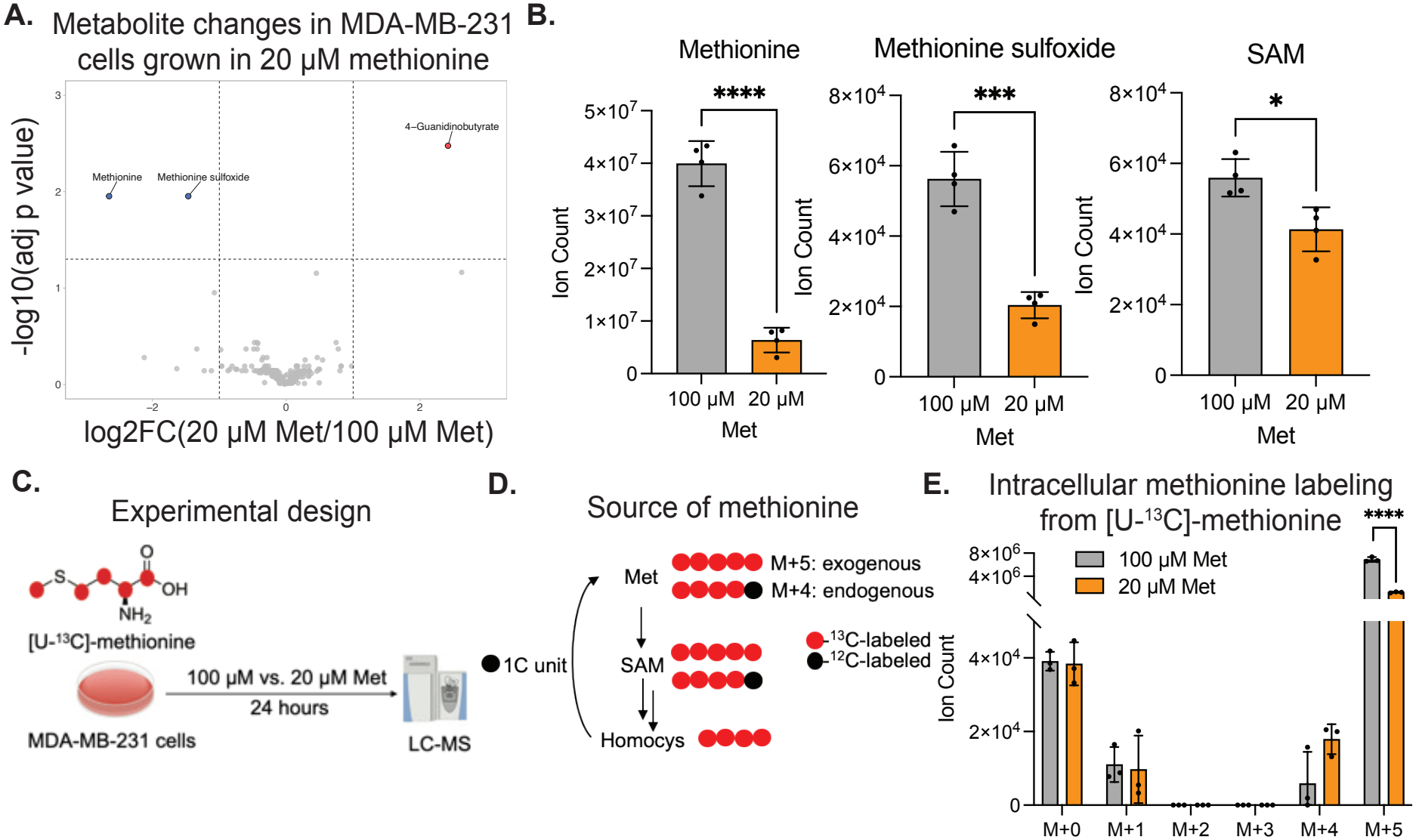
Metabolite level changes and source of intracellular methionine when extracellular methionine supply is reduced. (A) Volcano plot and (B) bar graphs of metabolite changes measured by LC-MS in MDA-MB-231 cells cultured in 20 or 100 µM methionine for 24 hours (n=4). (C) Schematic of [U^13^C]-methionine tracing experiment to measure methionine cycle activity. (D) Isotope labeling pattern of intracellular methionine representing exogenous and endogenous supply of methionine. (E) ^13^C-labeling of intracellular methionine in MDA-MB-231 cells after 24 hours with 20 or 100 µM [U^13^C]-methionine. All data are reported as mean ± SD, p value by unpaired t test, adjusted p value using the Benjamini-Hochberg procedure for (A) and replicates (n) indicated. * denotes p < 0.05, ** denotes p < 0.01, *** denotes p < 0.001, **** denotes p < 0.0001.

### Treatment with MAT2A inhibitor AG-270 reduces TNBC cell proliferation, colony formation and migration

Small molecule inhibitors to MAT2A are currently in clinical development for genomically defined tumors with MTAP-loss due to a heightened dependence on SAM availability.^18^ Consistent with the literature, our MDA-MB-231 and SUM-159PT cell line models of TNBC were negative for MTAP protein expression compared to the MTAP expressing sarcoma cell line HSSYII (Figure 3A).^30^ Pooled CRISPR screening data from DEPMAP shows that these two cell lines are sensitive to genetic loss of MAT2A (Figure 3B).^31^ Consistent with other cancer types, we found that these MTAP-loss TNBC cell lines were sensitive to treatment with the MAT2A inhibitor AG-270 (Figure 3C). To assess the impact on MAT2A inhibition on cellular characteristics associated with metastasis, we found that AG-270 treatment decreased the ability of MDA-MB-231 and SUM-159PT cells to form colonies and migrate (Figure 3D-G).

**Figure 3.**
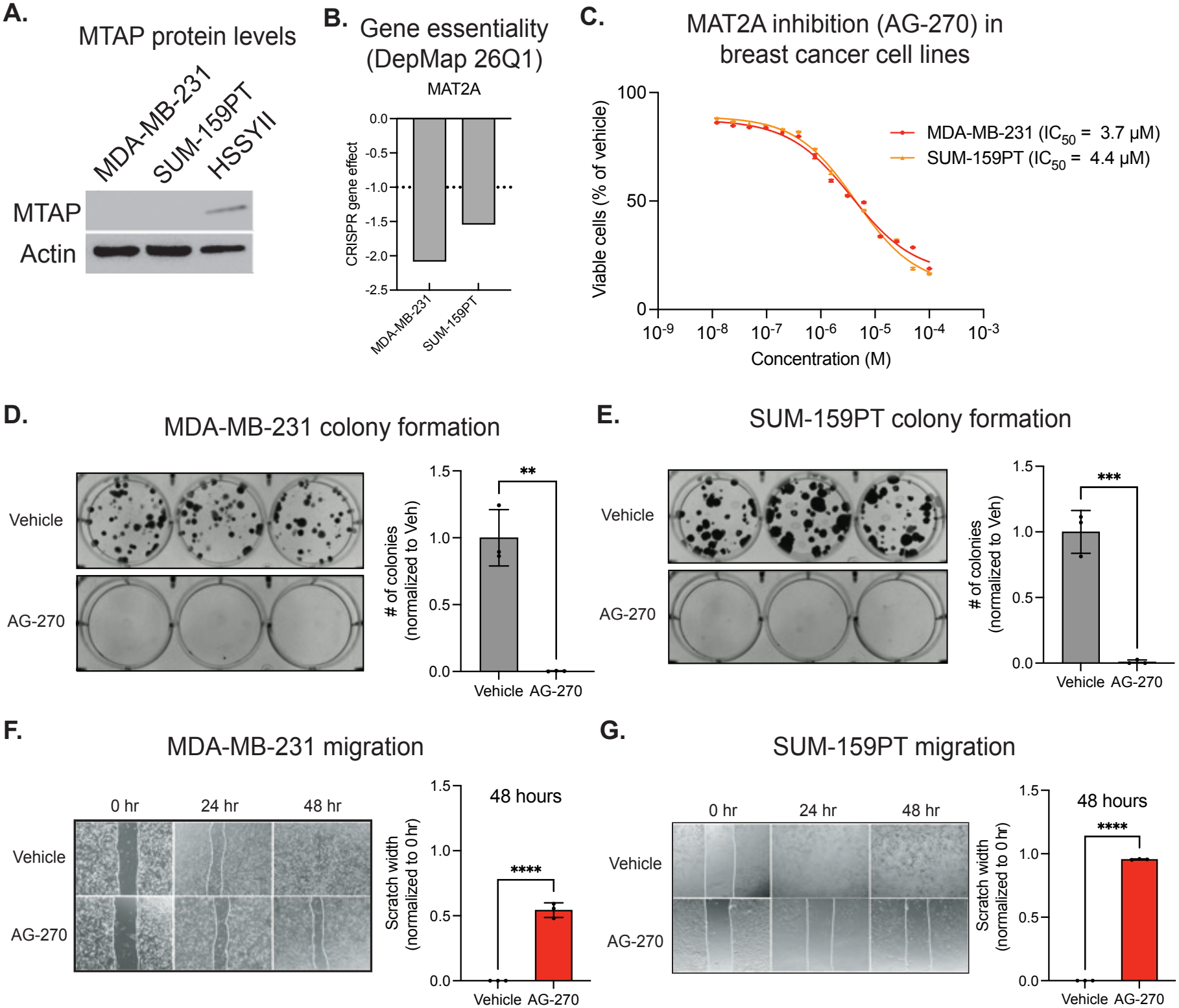
Treatment of MTAP-loss TNBC cell lines with MAT2A inhibitor AG-270. (A) Western blot of MTAP protein levels in MDA-MB-231, SUM-159PT, and HSSYII cell lines. (B) CRISPR gene effect score for MAT2A in MDA-MB-231 and SUM-159PT cell lines from DepMap 26Q1. (C) Dose response of AG-270 treatment of MDA-MB-231 and SUM-159PT after 72 hours. (D) MDA-MB-231 and (E) SUM-159PT colony formation after vehicle or 4 µM AG-270 treatment (n=3). (F) MDA-MB-231 and (G) SUM-159PT migration by scratch assay after vehicle or 4 µM AG-270 treatment (n=3). All data are reported as mean ± SD, p value by unpaired t test and replicates (n) indicated. * denotes p < 0.05, ** denotes p < 0.01, *** denotes p < 0.001, **** denotes p < 0.0001.

### Inhibition of SAM production from methionine depletes homocysteine levels

To characterize the metabolic consequences of blocking SAM production from methionine, we treated MDA-MB-231 cells with AG-270 and performed LC-MS metabolomics (Figure 4A). Principal component analysis and differential metabolite analysis revealed distinct metabolic profiles between vehicle- and AG-270-treated cells (Figure 4B-C). Unlike methionine deprivation, AG-270 treatment did not significantly alter intracellular methionine or methionine sulfoxide levels. However, consistent with methionine deprivation, SAM, MTA, and methylnicotinamide levels decreased (Figure 4D). Homocysteine, a metabolite linking the methionine cycle to the transsulfuration pathway, was also significantly reduced following AG-270 treatment. These changes were accompanied by decreased reduced glutathione (GSH), increased oxidized glutathione (GSSG), and a reduced GSH/GSSG ratio (Figure 4E–F). Together, these findings indicate that MAT2A inhibition induces metabolic alterations downstream of SAM depletion that are consistent with disrupted redox homeostasis and elevated oxidative stress.

**Figure 4.**
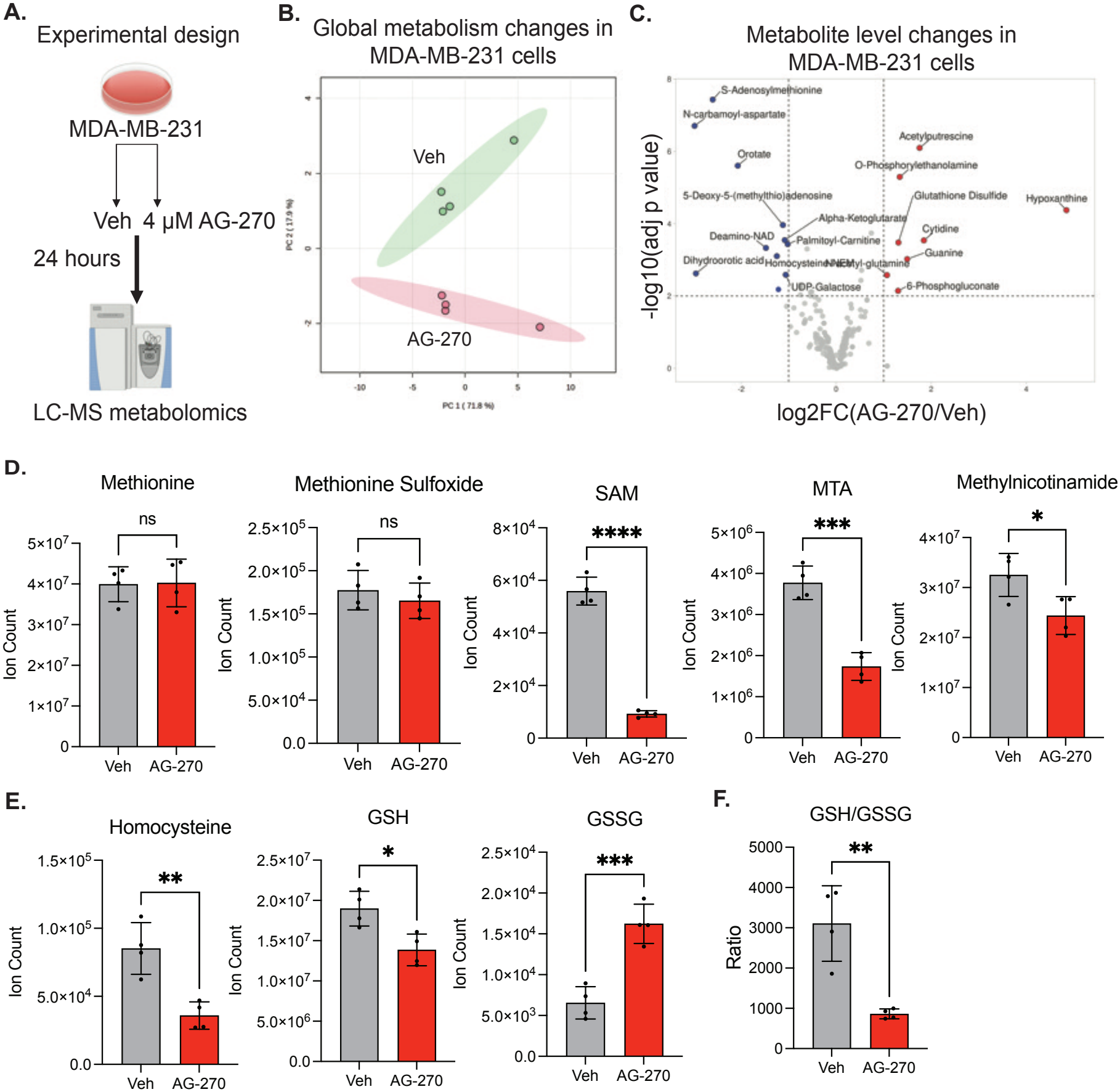
Metabolite level changes after treatment with MAT2A inhibitor AG-270. (A) Schematic of experiment to measure metabolite levels. (B) PCA plot, (C) volcano plot and (D-E) bar graphs of metabolite changes measured by LC-MS in MDA-MB-231 cells treated with vehicle or 4 µM AG-270 for 24 hours (n=4). All data are reported as mean ± SD, p value by unpaired t test, adjusted p value using the Benjamini-Hochberg procedure for (C) and replicates (n) indicated. * denotes p < 0.05, ** denotes p < 0.01, *** denotes p < 0.001, **** denotes p < 0.0001.

### Reducing TNBC cell growth by MAT2A inhibition is independent of disrupting homocysteine and polyamine synthesis

To evaluate the contribution of depleting the methionine cycle independent of the methylation disruption caused by reduced SAM availability, we performed rescue experiments by supplementing with homocystine in the culture media. Homocystine is taken up into the cells and broken down to elevate intracellular homocysteine levels.^11, 32^ AG-270 treatment retained the ability to block the growth of MDA-MB-231 and SUM-159 cells even when supplemented with 100 µM homocystine (Figure 5A-B). This suggests that the anti-growth effects of MAT2A inhibition in these TNBC cell line models are driven by SAM-depletion and disruption of SAM-mediated reactions rather than metabolite depletion of homocysteine and the methionine cycle downstream of SAM. One pathway that requires SAM and is critical for cellular proliferation is polyamine synthesis (Figure 1A).^33^ A consistent effect of both methionine deprivation and MAT2A inhibition in MDA-MB-231 cells is the elevation of N-acetylputrescine (Figure 5C-D). This suggests that polyamine synthesis may be disrupted due to the low availability of SAM causing putrescine to be diverted away from spermidine synthesis and toward N-acetylputrescine. To test this, we cultured MDA-MB-231 cells in media supplemented with polyamines. Excess availability of polyamines failed to rescue cell growth from AG-270 treatment, suggesting that polyamine synthesis is not limiting upon SAM depletion (Figure 5E).

**Figure 5.**
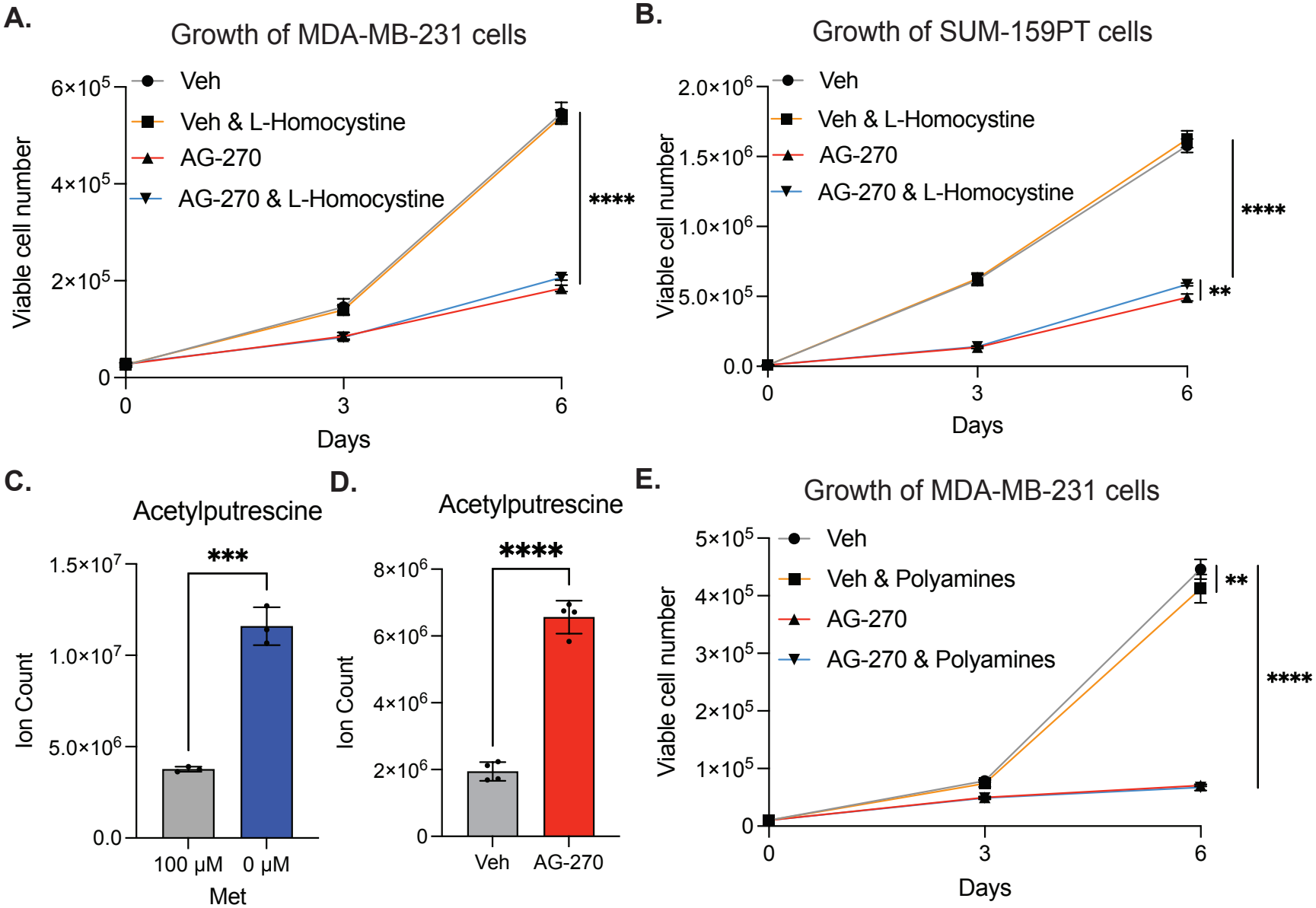
L-Homocystine and polyamine supplementation of TNBC cell lines treated with AG-270. (A) MDA-MB-231 and (B) SUM-159PT cell line growth following vehicle or 4 µM AG-270 treatment with or without supplementation of 100 µM L-Homocystine (n=6). (C) Acetylputrescine levels measured by LC-MS in MDA-MB-231 cells following 24 hours with 0 µM or 100 µM methionine (n=3). (D) Acetylputrescine levels measured by LC-MS in MDA-MB-231 cells following 24 hours of vehicle or 4 µM AG-270 treatment (n=4). (E) MDA-MB-231 cell line growth following vehicle or 4 µM AG-270 treatment with or without supplementation of polyamines (putrescine, spermidine & spermine) (n=6). All data are reported as mean ± SD, p value by one-way ANOVA and Tukey’s multiple comparison test in (A), (B) and (E), and unpaired t test in (C-D), and replicates (n) indicated. * denotes p < 0.05, ** denotes p < 0.01, *** denotes p < 0.001, **** denotes p < 0.0001.

## DISCUSSION

There is clinical motivation for including a subset of TNBC patients in future studies investigating interventions with pharmacological inhibitors targeting MAT2A. From genomic profiling, rates of MTAP loss in breast cancer seem to be fairly low (2.8% in metastatic breast cancer cases), yet the triple negative subtype was enriched for MTAP loss.^21^ MTAP-loss tumors also showed higher co-occurrence of BRCA1 and PTEN alterations, consistent with a homologous recombination and DNA repair-deficient biology. MTAP protein levels are also lower in TNBC tumors when compared to other breast cancer subtypes.^30^ This reduction in MTAP expression is associated with more aggressive disease as indicated by higher tumor recurrence and shorter overall survival.^34^ These observations support further investigation of MAT2A inhibitors as a potential therapeutic strategy for patients with MTAP-deficient TNBC.

Previous work with PARP inhibitors has indirectly suggested that TNBC tumors with MTAP-loss are sensitive to SAM depletion. PARP inhibition disrupted MAT2A expression leading to reduced SAM levels and the single patient who achieved a complete response carried a homozygous MTAP deletion.^35^ Our work further validates that MTAP-loss TNBC cell lines have reduced cell growth, colony formation and migration capability following SAM depletion by MAT2A inhibition. Despite this rationale, no active trial of a MAT2A inhibitor currently designates a breast cancer cohort. The first-in-human AG-270 phase I trial (NCT03435250), which consisted of 40 patients with MTAP-deleted solid tumors or lymphoma, did not report the inclusion of any breast cancer patients.^23^ Consequently, MTAP-loss TNBC is thus a biologically rational indication for future inclusion in MAT2A inhibitor development programs.

The rationale for developing small molecule chemical inhibitors of MAT2A has been focused on the single metabolic disruption of depleting the global methyl donor SAM to block tumor growth in a genomically defined yet cancer-type agnostic fashion. In the MTAP-loss setting, MTAP is no longer available to catabolize MTA leading to its dramatic accumulation. Since MTA acts as an inhibitor of the histone arginine methyltransferase PRMT5, this elevation in MTA leads to a reduction in dimethylarginine levels.^36^ Because MAT2A is the enzyme that generates SAM from methionine, pharmacological inhibition of MAT2A reduces SAM availability, thereby further suppressing PRMT5-mediated methylation.^17^ This causes reduced PRMT5-dependent mRNA splicing, preventing removal of introns in DNA damage response genes, leading to the accumulation of unrepaired DNA damage.^19, 37^ However, since SAM is the global methyl donor required by all methyltransferases, there is growing evidence that disruption to other SAM-dependent reactions can contribute to the anti-cancer efficacy. In H3K27M-mutant diffuse midline gliomas, MAT2A knockdown depletes the elongation mark H3K36me3 and globally reprograms the transcriptome away from the neural progenitor identity the tumor depends on.^38^ In TNBC and glioblastoma, SAM depletion reduces methylation of the DNA repair enzyme MRE11, reducing its recruitment to double-strand breaks and thus preventing homologous recombination.^35, 39^

Previous work has explored the consequences of SAM depletion due to MAT2A inhibition. Here we define the metabolic alterations that occur downstream of SAM and found that this block of the methionine cycle also resulted in depletion of homocysteine. Homocysteine supplementation failed to rescue AG-270 growth arrest in our models indicating that the primary metabolic perturbation driving growth defects is SAM depletion. However, this finding does indicate that small molecule inhibitors of MAT2A can have broader metabolic effects on the methionine cycle that could impact cell growth and other biological processes, particularly in tumors with a higher dependence on the folate cycle for re-generation of methionine or transsulfuration pathway activity.

Homocysteine is the node where the methionine and folate cycles are joined through the remethylation of homocysteine to methionine by methionine synthase (MTR). This is the only reaction that consumes the one-carbon carrying folate species 5-methyl-THF and, in the same step, regenerates free THF.^40^ Because 5-methyl-THF is the dominant folate species in human circulation, cells depend on MTR flux to liberate the THF scaffold from the circulating folate pool.^41^ Slowing MTR flux, as would occur when its substrate homocysteine is depleted, therefore traps one-carbon units as 5-methyl-THF and starves the THF-dependent steps of purine and thymidylate biosynthesis. In MTR knockout cells, folate is trapped as 5-methyl-THF, limiting availability of usable one-carbon units, leading to the accumulation of purine intermediates and a reduction in nucleotide levels.^29, 42^ Our work here shows that MTR flux is low in the MDA-MB-231 cells as indicated by the minor M+4 signal in methionine from the [U^13^C-]-methionine tracing experiment. The reduction in homocysteine caused by AG-270 treatment could presumably decrease MTR flux further contributing to folate trapping in the form of 5-methyl-THF and disrupt purine biosynthesis. The inability of the homocystine supplementation to rescue the cell growth of the AG-270 treated TNBC cell lines suggests this folate trapping mechanism was not a significant perturbation in this setting. Yet in other cell or tumor types with high nucleotide demand and limited free-folate supply, MAT2A inhibition could impose a blockage in nucleotide synthesis downstream of the primary depletion of methylation substrates.

The alternative fate of homocysteine is through the transsulfuration pathway for cysteine and glutathione synthesis. Homocysteine is the substrate for cystathionine beta-synthase (CBS), and the rate of transsulfuration is dependent on the methionine cycle flux to generate homocysteine.^43^ While not limiting in the MDA-MB-231 and SUM-159PT cell lines grown under nutrient rich culture conditions, transsulfuration is not dispensable in tumor microenvironments where interstitial cystine falls below plasma leading to depletion of cysteine as tumors enlarge.^43^ CBS knockout reduces tumor growth in vivo, lowers glutathione levels, and is not compensated by increased cystine uptake.^43^ Because glutathione is the limiting substrate for the antioxidant system, this work suggests that MAT2A inhibition could further disrupt antioxidant defenses in tumors dependent on homocysteine supply for transsulfuration flux.

Our metabolomics analysis revealed that one of the largest increased metabolites after AG-270 treatment was the modified polyamine N-acetylputrescine. Polyamines are obtained from a combination of uptake and de novo synthesis from arginine, and are critical for cellular proliferation by supporting protein translation and chromatin compaction.^33, 44^ The conversion of the polyamine putrescine to the polyamines spermidine and spermine requires decarboxylated SAM, which is generated from the cellular SAM pool.^45^ Consequently, a depletion in SAM by AG-270 would be expected to disrupt the synthesis of downstream polyamines from putrescine. If not converted to downstream polyamines, putrescine is acetylated by putrescine N-acetyltransferase (PAT) to generate N-acetylputrescine, which is one of the principal excreted forms of polyamines.^46^ Our finding of elevated N-acetylputrescine is consistent with AG-270 diverting putrescine flux away from spermidine and spermine synthesis and toward N-acetylputrescine for cellular clearance. N-acetylputrescine levels are usually highly correlated with and reflect cellular putrescine levels.^47^ Putrescine itself is too polar to be reliably detected and quantified using HILIC LC-MS, and a dedicated chemical derivatization method is needed.^48^ Therefore, our current study focuses on the global metabolomic characterization and uses N-acetylputrescine as the proxy for putrescine levels. Our future work will include derivatization to monitor the levels of putrescine, spermidine and spermine. While this disruption in polyamine synthesis was not limiting for cellular growth in MDA-MB-231 cells, as indicated by lack of cell growth rescue by polyamine supplementation during AG-270 treatment, this does provide evidence that N-acetylputrescine holds promise as an informative marker of on-target activity of MAT2A inhibitors. The first-in-human Phase I trial of AG-270 defined target engagement with two systemic and one tumor biomarker.^23^ The systemic markers, measured by LC-MS/MS in plasma as proximal target engagement, were SAM and methionine. The tumor marker, measured in paired biopsies as distal pathway inhibition, was the level of symmetrically dimethylated arginine residues by immunohistochemistry. As biomarkers, measurements of SAM and methylated arginine levels each have limitations. SAM is a chemically labile analyte in biofluids, with a reactive sulfonium center prone to hydrolysis and oxidation that requires acidic conditions to be reliably quantified.^49–51^ Protein arginine methylation levels require an invasive tumor biopsy limiting the ability to track dynamics over the course of treatment. Consequently, N-acetylputrescine is worth considering as a supplementary readout of the same on-target inhibition of MAT2A causing a depletion in SAM levels. Clinical monitoring of N-acetylputrescine levels in plasma or urine has been established and demonstrated value in both lung cancer and Parkinson’s disease.^52, 53^

## CONCLUSION

Pharmacological targeting of MAT2A by AG-270 reduced SAM levels in MTAP-loss TNBC cells to block cell growth. This disrupted the methionine cycle to decrease homocysteine levels in a cell growth independent manner.

## DATA AVAILABILITY

LC-MS metabolomics data will be deposited at the National Metabolomics Data Repository.

## AUTHOR CONTRIBUTIONS

S.S.: Conceptualization, formal analysis, methodology, writing-original draft; Y.L.: Conceptualization, formal analysis, methodology, writing-original draft; E.L.: Conceptualization, formal analysis, methodology, writing-original draft; E.H.: Methodology; M.S.M.: Methodology; M.E.D.: Methodology; X.S.: Investigation, writing-review and editing; M.J.M.: Conceptualization, funding acquisition, formal analysis, investigation, project administration, resources, supervision, writing-original draft, writing-review and editing.

## FUNDING

This work was supported in part by National Institute of Health (NIH) Grant R35GM154956 (M.J.M.) and by the New Jersey Health Foundation research award (M.J.M.). Post-doctoral fellowship support was provided from the INSPIRE Grant K12GM093854 (S.S.). Services in support of the research project were provided by the Metabolomics Shared Resource at Rutgers Cancer Institute which is supported, in part, with funding from NIH-National Cancer Institute Cancer Center Support Grant P30CA072720. This content is solely the responsibility of the authors and does not necessarily represent the official views of the NIH.

## NOTES

The authors declare no competing interests.

## ACKNOWLEDGEMENTS

We are grateful to members of the McBride laboratory for insightful discussions and the members of the Metabolomics Shared Resource at Rutgers Cancer Institute for assistance with metabolomics analysis.

## AI DISCLOSURE

The authors used Heureka Bench to edit text to improve readability and clarity. All content was independently verified by the authors, who take full responsibility for the reported work.

## Notes

### Competing Interest Statement

The authors have declared no competing interest.

